# AbGround:Independent benchmarking of AI-designed VHH antibodies reveals a reproducibility gap

**DOI:** 10.64898/2026.11.30.770269

**Authors:** Yukun Zhang, Gangyu Sun, Huiyi Li, Liang Zhang, Bozitao Zhong, Wei Huang, Yang Tan, Fang Wu, Fan Jiang, Yuanxi Yu

## Abstract

Recent advances in artificial intelligence (AI) have raised the prospect of routinely designing high-affinity antibodies with limited experimental screening. We introduce AbGround, an experimental benchmark for AI-designed antibodies, and apply it to VHHs in two settings: independent reassessment of published binders and prospective testing of newly designed candidates. Of 124 published VHHs selected for reassessment, only 46 yielded a fitted dissociation constant under our assay conditions. Among these, 21 also showed nonspecific signals in the initial screen. In a prospective campaign, nine of 221 IL-7R*α* candidates yielded fitted affinities of 8.8–37.6 nM, whereas none of 105 PD-L1 candidates yielded a reportable affinity. Across published kinetic records for these two targets, AI-designed binders showed lower median association rates and higher median dissociation rates than patent-derived reference molecules. The VHHs characterized in our study also varied substantially in thermal stability, heat-induced aggregation and nonspecific binding. These findings suggest that the best reported affinities can give an overly optimistic view of current design performance. For antibody discovery, a larger experimental benchmark spanning multiple targets and design methods is needed to assess how reliably these methods yield specific binders and to characterize the binding kinetics and biophysical stability of those binders.

**Graphical abstract:** 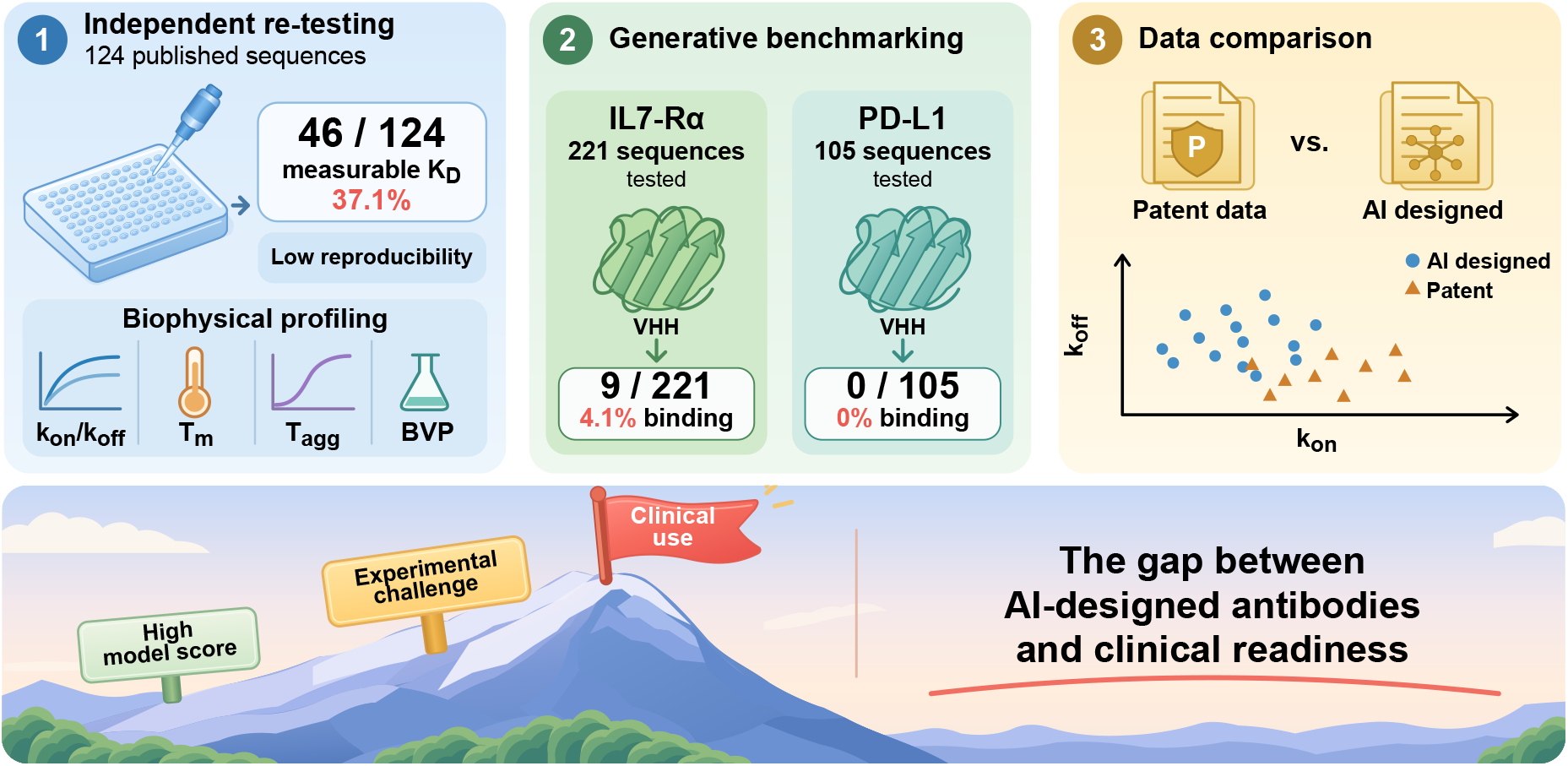

## Introduction

*De novo* design of antibodies against a chosen target or epitope could substantially reduce experimental screening early in drug discovery. AlphaFold2 transformed single-protein structure prediction in 2020. Modelling antibody–antigen interfaces remained a challenge. In 2024, AlphaFold3 extended structure prediction to a broader range of biomolecular complexes and improved the accuracy of antibody–antigen modelling ^1–3^. Subsequent models, including Protenix-v2, OpenDDE and Mol-1, have continued to refine predictions of these interfaces^4–6^.

Progress in structure prediction has supported two broad approaches to *de novo* antibody design ^7–11^. In conditional generation, the target or epitope guides the generation of candidate antibodies. Experiments with single-domain antibodies (VHHs), an increasingly prominent therapeutic format, illustrate this progress. RFantibody generated VHHs that recognized predefined epitopes and reported hit rates of 0% to 2% across tested targets^9^. The first BoltzGen preprint reported nanomolar binders for six of nine new targets after testing at most 15 candidates per target ^12^, and PPIFlow reported subnanomolar binders across multiple targets^13^. A second approach uses structure prediction to guide iterative refinement, through structure hallucination in HalluDesign and language-model-guided optimization in OpenDDE-Harness^14,15^.

Finding a nanomolar binder in a small screen gives drug discovery teams a reason to try these methods on their own targets. Their value in a new programme depends on how reliably they yield specific binders at a feasible screening scale. In the prospective, blinded AIntibody benchmark, performance varied across design tasks^16^. The decision to advance a high-affinity binder also depends on its physicochemical properties.

Here we introduce AbGround, an experimental benchmark for AI-designed antibodies, and apply it first to VHHs. We independently assessed binding in previously reported designs to determine how often we could quantify affinity and how closely our estimates agreed with published values. We then tested new candidates prospectively against IL-7R*α* and PD-L1. For IL-7R*α*, we matched initial candidate counts across combinatorial workflows and estimated computational expenditure at each stage. For the same two targets, we compared published association and dissociation rates for AI-designed binders with patent-derived reference records. We also characterized the thermal stability, aggregation and nonspecific binding of the binders we recovered. Together, these analyses assess how reliably current workflows yield specific binders and characterize the candidates available for further development.

## Results

### Independent assessment finds limited recovery of quantifiable binding and frequent nonspecific signals

Published VHH design campaigns span diverse targets with limited overlap across methods. Some reports give the affinity of their strongest binder without specifying how many candidates were screened, limiting direct comparisons of hit rates (Fig. 1a). To test how much of the published evidence carries over under common assay conditions, we independently assessed target binding in 124 AI-designed single-domain antibodies (VHHs) previously reported to bind their intended targets.^1^

**Fig. 1.**
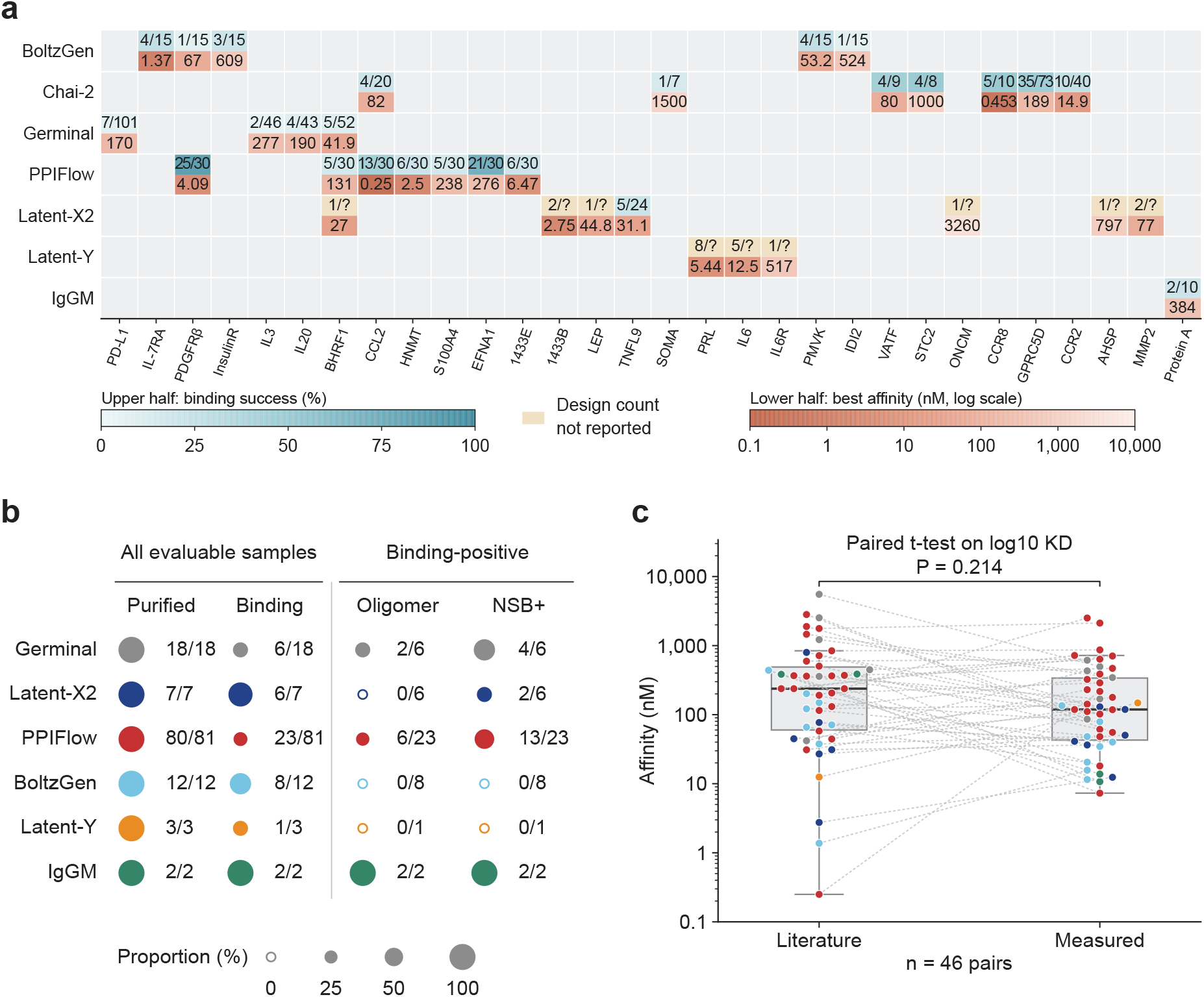
Independent assessment of previously reported VHHs. a, Published hit rates and best reported affinities by design method and target. b, Purification, binding, oligomer records and nonspecific binding by design method. Fractions show the numerator and denominator for each endpoint. c, Published and independently measured affinities for 46 pairs. Lines connect measurements for the same design.

Of the 124 designs selected for assessment, including samples affected by purification failure or reagent limitations, 46 (37.1%) yielded a fitted dissociation constant (*K*_D_) (Fig. 1b and Supplementary Fig. 1). Among those 46 designs, 21 also showed nonspecific signals in the initial single-concentration screen. In some cases, the nonspecific signal exceeded the response to the intended target even when curve fitting returned a nanomolar estimate. Several samples with fitted affinities were also flagged for higher-order species or insufficient purity (Supplementary Fig. 2). The fitted values therefore span different levels of experimental support for specific binding. Biolayer interferometry (BLI) sensorgrams and corresponding fits for these 46 VHHs are shown in Supplementary Figs. 3–5. Agreement with published affinities varied across individual molecules (Fig. 1c). Among 46 designs with directly comparable values, 18 were within threefold of the reported *K*_D_ and 14 differed by more than an order of magnitude in either direction. One CCL2-directed VHH reported at 0.25 nM yielded a fitted *K*_D_ of 217 nM in our assay. Higher-order species were detected in this sample, complicating the comparison. Recovery also differed by target within the same method. All four published BoltzGen designs against IL-7R*α* yielded fitted affinities, and none of three corresponding designs against InsulinR yielded a fitted value under the tested conditions.

### Prospective campaigns yield few binders, with most hits in two workflows

Prospective testing measures the yield of designs selected for experimental evaluation^16^. Against IL-7R*α*, we benchmarked combinations of backbone generation and sequence design methods, including ProteinMPNN ^17^, alongside the native BoltzGen workflow (Fig. 2a and Supplementary Fig. 6). The combinatorial workflows started with matched candidate counts and differed in some downstream selection rules. Of 221 selected candidates, 219 (99.1%) yielded soluble purified protein, and nine (4.1%) showed quantifiable binding (*K*_D_ = 8.8–37.6 nM). Most losses occurred between protein purification and measurement of target binding. The 4.1% yield is calculated among computationally shortlisted designs.

**Fig. 2.**
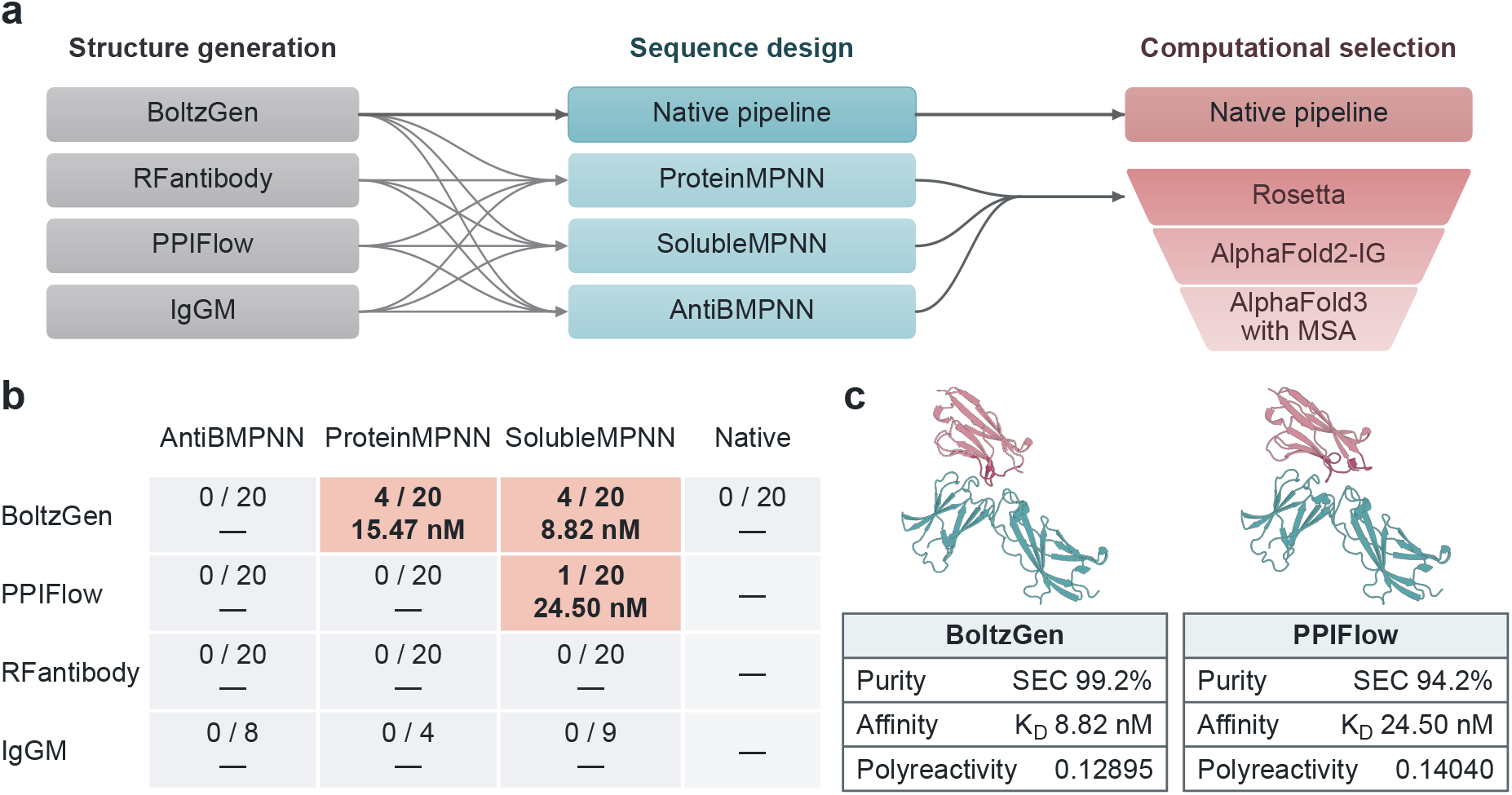
Prospective IL-7R*α* campaign. a, Structure generation, sequence design and computational selection workflows. b, Binding outcomes by workflow, with hit counts and numbers tested. c, Representative BoltzGen- and PPIFlow-derived VHH complexes, with purity, affinity and polyreactivity measurements.

Eight of the nine IL-7R*α* hits came from two workflows pairing BoltzGen backbones with ProteinMPNN (4/20) or SolubleMPNN (4/20). PPIFlow paired with SolubleMPNN yielded one hit among 20 selected candidates, and the native BoltzGen workflow yielded none among 20 candidates (Fig. 2b). Figure 2c shows two representative complexes. Supplementary Fig. 7 shows the complex structures, biolayer interferometry (BLI) sensorgrams and size-exclusion chromatography (SEC) profiles for all nine hits. In the PD-L1 campaign, none of 105 prospectively tested candidates yielded a reportable *K*_D_. Reporting soluble protein recovery separately from quantifiable binding distinguishes candidates available for testing from those with measurable binding.

Screening and structural verification accounted for 87.6% of estimated computational expenditure in the IL-7R*α* campaign (Supplementary Fig. 8). Most computational cost was therefore incurred before experimental testing, while prioritizing candidates.

### Similar equilibrium affinities can conceal distinct association and dissociation kinetics

For a simple binding interaction, equilibrium affinity (*K*_D_ = *k*_off_ */k*_on_) summarizes binding strength as a single ratio. Binders with similar affinities can associate and dissociate at different rates, with implications for target engagement and binding duration^18,19^. We compiled 173 published kinetic records across PD-L1 (6 AI-designed VHH records, 56 records from other AI-designed binders and 10 patent-derived records) and IL-7R*α* (16, 79 and 6 records, respectively) (Fig. 3a,b).

**Fig. 3.**
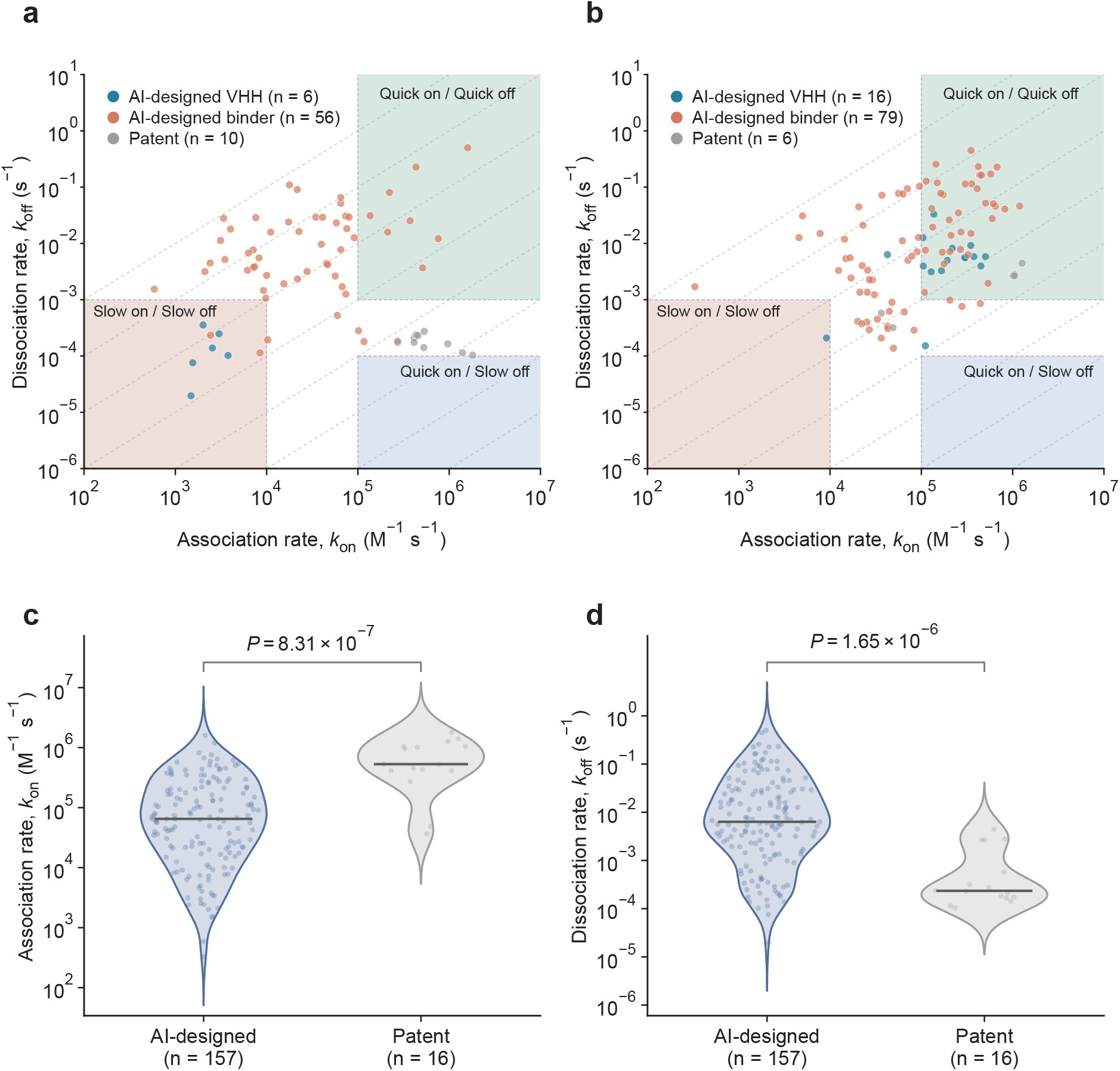
Binding kinetics for AI-designed and patent-derived binders. a,b, Association and dissociation rates for PD-L1 (a) and IL-7R*α* (b). Symbols distinguish AI-designed VHHs, other AI-designed binders and patent-derived records. c,d, Distributions of association (c) and dissociation (d) rates for the two targets shown above (157 AI-designed and 16 patent-derived records).

In the pooled comparison of 157 AI-designed and 16 patent-derived records, the AI-designed records showed a lower median association rate and a higher median dissociation rate, with overlapping distributions (Fig. 3c,d). Target-specific plots show the kinetic ranges for the two targets individually (Fig. 3a,b). The pooled records differ in scaffold, assay conditions and prior optimization, and individual sequences can contribute more than one record. Evaluating *k*_on_ and *k*_off_ alongside *K*_D_ preserves distinctions relevant to selecting candidates for particular kinetic profiles.

### Confirmed binders vary in thermal stability, aggregation and nonspecific binding

Further characterization of binding-positive candidates considers thermal unfolding, aggregation and nonspecific binding ^16,20^. We profiled 39 binding-positive VHH samples from the independent assessment and prospective cohorts. First thermal transition temperature (*T*_m_) was measured in 36 samples, aggregation onset temperature (*T*_agg_) in 29 and baculovirus particle (BVP) binding, a measure of nonspecific binding, in 38 (Fig. 4) ^21^.

**Fig. 4.**
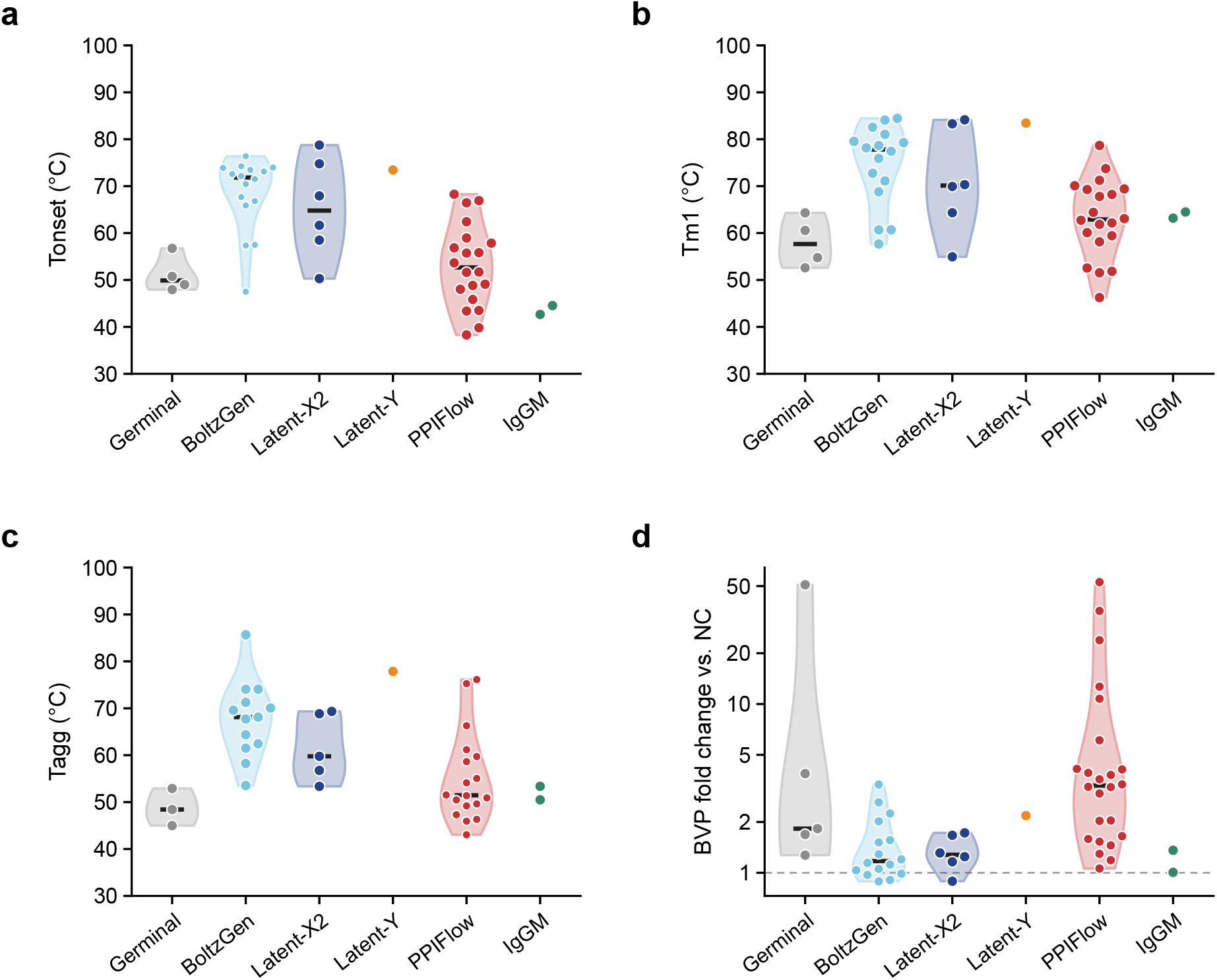
Biophysical measurements by design method. a, Thermal unfolding onset temperature. b, First thermal transition temperature. c, Aggregation onset temperature. d, BVP signal expressed as fold change relative to the negative control.

BoltzGen-derived binders had higher median *T*_m_ (78.2 *^◦^*C) and *T*_agg_ (68.8 *^◦^*C) than PPIFlow-derived binders (63.7 *^◦^*C and 51.2 *^◦^*C, respectively), with overlap in both distributions (Fig. 4b,c). PPIFlow-derived samples showed more dispersed BVP signals, with elevated signals in a subset, and BoltzGen-derived samples clustered at lower signals (Fig. 4d). These differences describe the samples tested, whose groups differed in target, framework and how candidates entered the cohort. Considering oligomer annotations alongside the biophysical measurements allows the properties of individual binders to be evaluated together.

## Discussion

Advances in protein structure prediction, diffusion modeling, and sequence design have expanded the range of approaches available for de novo antibody design. The primary backbone-generation models benchmarked in this study used ∼5–11 GiB of peak GPU memory for inference (Supplementary Fig. 9) under the configurations tested. Peak memory captures only one component of the resources used in a design campaign. In AbGround, a separate challenge was efficiently identifying candidates that combine measurable target binding with suitable kinetics and biophysical properties.

In the IL-7R*α* campaign, backbone generation and sequence design accounted for 12.4% of estimated computational expenditure. Screening and structural verification accounted for the remaining 87.6% (Supplementary Fig. 8). Nine of the 221 shortlisted candidates yielded fitted affinities of 8.8–37.6 nM. In the separate PD-L1 campaign, none of 105 shortlisted candidates yielded a reportable affinity. These cost estimates apply to the screening stages and resource prices used in the first campaign. The screening scores characterize predicted interactions and are complemented by independent kinetic and biophysical measurements.

Computational screening scores and experimental measurements describe different aspects of a candidate. While interface energies, structure prediction confidence scores, and geometric self-consistency capture static structural features, the kinetic comparison draws on published measurements, and the biophysical analysis describes the VHH samples characterized here. In particular, although *K_D_* is routinely treated as a single summary metric of affinity, identical *K_D_* values can arise from markedly different combinations of *k* _on_ and *k* _off_. Across the 173 kinetic records for PD-L1 and IL-7R*α*, AI-designed binders had a lower median association rate and a higher median dissociation rate than patent-derived references, although the distributions overlapped. Of the 157 AI-designed records, 22 were VHHs and 135 were other binding proteins. Differences in molecular format, assay conditions, and selection history limit attribution to design origin. Reporting both rates alongside the equilibrium affinity preserves differences between binders with similar affinities.

Beyond binding kinetics, target binding activity itself cannot be equated with developability ^16,20,22^. Biophysical characterization of our binding-positive VHHs showed variation across the samples tested in thermal stability, heat-induced aggregation, and nonspecific binding. For example, BoltzGen-derived binders had higher median thermal unfolding and aggregation onset temperatures alongside tightly clustered, low nonspecific binding signals, whereas a subset of PPIFlow-derived binders exhibited reduced thermal stability and elevated nonspecific binding. These groups differed in target, framework, and route into the cohort, which limits attribution of the observed differences to a design method. Linking binding kinetics, thermal stability, aggregation onset, and nonspecific binding by sample identifier would allow readers to assess which properties occur together in individual VHHs.

Cross-study benchmarking requires standardized experimental records for both positive and negative outcomes. While current generative models leverage vast protein databases to learn sequence and structural priors, equivalent volumes of uniformly measured experimental data for binding kinetics, conformational stability, and nonspecific binding remain scarce. Our independent reassessment illustrates the importance of reporting which samples could be evaluated. Of the 124 published VHHs selected for reassessment, 46 yielded a fitted *K_D_* under our assay conditions. The denominator includes designs for which purification or reagent availability precluded a quantitative result. Among the 46 paired measurements, 18 were within threefold of the published value and 14 differed by more than tenfold. Of the 46 samples with fitted values, 21 showed nonspecific signals in the initial screen. Moreover, inconsistent experimental protocols and positivity thresholds across studies restrict the direct utility of existing literature data for cross-model benchmarking and supervised training^16,23^. Recording the outcome at each stage would distinguish candidates that yielded no measurable binding from those for which testing was incomplete. Linking those outcomes to the original computational scores would also allow proposed predictors to be evaluated against experimental measurements.

In summary, AbGround brings experimental evidence together across candidate generation, selection, and characterization. The prospective campaigns illustrate why hit counts should be reported alongside the number tested for each target and workflow. Standardized experimental benchmarks can link generation and filtering decisions to measured kinetics and biophysical outcomes. For readers comparing workflows, the strongest affinity is easier to interpret alongside the experimental yield, sample-quality annotations, and cost of selecting candidates for testing.

## Methods

### Analysis of public binding kinetics data

Binding kinetic records were curated from published literature, public databases, and patent filings, extracting association rate constants (*k* _on_, M*^−^*^1^s*^−^*^1^), dissociation rate constants (*k* _off_, s*^−^*^1^), design methodologies, and target annotations. For the two targets shown in Fig. 3, we included 173 records with complete, strictly positive rate constants and unambiguous provenance (157 AI-designed and 16 patent-derived). Analyses were conducted at the experimental record level, retaining repeated sequences across distinct experimental measurements.

Association and dissociation rates were plotted on logarithmic axes for each target. The two AI-designed categories were pooled for comparison with the patent-derived records across both targets. Group comparisons were performed using two-sided Wilcoxon rank-sum tests^24^ with tie and continuity corrections, reporting unadjusted *P* values in Fig. 3c,d. Equilibrium dissociation constants were calculated as *K_D_* = *k* _off_ / *k* _on_.

### Structure–sequence combinatorial benchmarking on IL-7Rα

#### Targets and VHH design space

The IL-7Rα benchmark used four VHH frameworks: 3EAK, 5JDS, CAMV_U0058, and V7R-2E9.

By original PDB residue numbering, the IL-7R*α* antigen structure was derived from chain B of PDB 3DI2^25,26^, spanning 195 residues (residues 17–211), with design hotspots at B58, B59, B80, B81, B82, B139, B192, and B193. Frameworks 3EAK, 5JDS, CAMV_U0058_best, and V7R-2E9_best were annotated for complementarity-determining regions (CDRs) and framework regions according to the IMGT numbering scheme via ANARCI ^27^.

Four backbone-generation methods (BoltzGen, RFantibody, PPIFlow, and IgGM) were cross-combined with three sequence-design methods (ProteinMPNN, SolubleMPNN, and AntiBMPNN) ^9,12,13,17,28–30^. Each backbone generator produced 5,000 backbones per framework (20,000 backbones in total), and each sequence designer sampled four sequences per backbone, generating 960,000 origin-tracked designs. Pooling across the four frameworks yielded 80,000 designs per backbone and sequence design combination across 12 strategies.

PPIFlow and RFantibody sampled variable CDR lengths within the ranges specified in the table below. Because the IgGM command-line interface performs fixed-length design based on X masks in the input FASTA without CDR length sampling, native framework CDR lengths were retained for IgGM. BoltzGen generated CDRs according to the design masks and insertion length configurations defined for each framework.

| **VHH Framework** | **Native CDR1/CDR2/CDR3 Length** | **Variable CDR1 Length** | **Variable CDR2 Length** | **Variable CDR3 Length** |
|---|---|---|---|---|
| **3EAK** | 11 / 8 / 18 | 9–13 | 6–10 | 12–25 |
| **5JDS** | 8 / 8 / 21 | 6–10 | 6–10 | 15–28 |
| **CAMV_U0058** | 8 / 8 / 25 | 6–10 | 6–10 | 19–32 |
| **V7R-2E9** | 8 / 8 / 11 | 6–10 | 6–10 | 5–18 |

#### Backbone generation and sequence design

Backbone generation used each method’s default VHH design configuration, adapted to the starting frameworks and matched sampling budgets:

- **BoltzGen** was executed using the nanobody-anything protocol with 500 diffusion sampling steps and a batch size of 1; its native inverse-folding module generated 4 sequences per backbone as an independent branch.
- **PPIFlow** utilized the nanobody model with 100 sampling timesteps, batch size 1, and stochastic differential equation (SDE) sampling disabled, employing exponential and linear schedules for rotation (rotation schedule rate = 10) and translation, respectively.
- **RFantibody** ran the RFdiffusion module with 50 diffusion timesteps and final step 1.
- **IgGM** was executed with 10 generation steps, temperature 1.0, and chunk size 64.

Prior to sequence design, all complexes were standardized with the VHH as chain A and the antigen as chain B, numbered sequentially starting from 1. Designable CDR positions were assigned according to each backbone’s origin metadata: design masks for BoltzGen, per-structure CDR annotations for PPIFlow, H1/H2/H3 PDB remarks for RFantibody, and input FASTA X masks for IgGM. Antigen sequences, fixed framework sequences, and backbone atom completeness were verified; missing backbone atoms in IgGM outputs were reconstructed using PDBFixer^31^ while preserving existing atomic coordinates.

All three MPNN models redesigned only the CDRs while keeping VHH frameworks and antigen sequences fixed. Four sequences were sampled per backbone at a sampling temperature of 0.1, batch size 4, and zero backbone noise, excluding cysteine and unknown residues at designable positions while preserving native framework cysteines. ProteinMPNN and SolubleMPNN used the v_48_020 weights (with soluble weights enabled for SolubleMPNN), and AntiBMPNN used antibmpnn_000^17,29,30^. For IL-7R*α*, designed sequences were threaded onto their corresponding backbones and subjected to side-chain packing via LigandMPNN^32^ (3 denoising steps, 16 internal samples) across both VHH and antigen chains while holding backbone coordinates fixed.

#### Rosetta initial filtering

Designed complexes were evaluated using the beta_nov16 energy function following three rounds of FastRelax allowing backbone, side-chain, and rigid-body inter-chain minimization ^33,34^. Interface ΔΔ *G* was computed across five replicates with side-chain repacking and minimization after outlier removal, reported in Rosetta Energy Units (REU), alongside ΔΔ *G* / ΔSASA (REU Å*^−^*^2^). Buried unsatisfied polar atoms (BUNS) and contact molecular surface scores were also calculated. Designs advancing to AF2 verification were required to satisfy ΔΔ *G* < *−*20 REU, ΔΔ *G* / ΔSASA *≤ −*0.02 REU Å*^−^*^2^, BUNS *≤* 2, and contact molecular surface *≥* 200. Under these criteria, 326,910 designs for IL-7R*α* advanced to AF2 evaluation. Score distributions by sequence-design model are shown in Supplementary Fig. 10.

#### AlphaFold2 structural verification

AF2 predictions were performed using AlphaFold-Multimer v2 (model_3) with 3 recycles, initialized from the designed complex coordinates with separate structural templates supplied for the VHH and antigen chains ^1,2,35^ and single-sequence MSAs for both chains. Interface PAE was defined as the average of mean inter-chain PAE values in both directions (VHH-to-antigen and antigen-to-VHH), with interface PAE < 10 Å required to pass AF2 verification. Supplementary Fig. 11 shows interface scores by backbone generator and AF2 interface PAE distributions by design method.

#### AlphaFold3 candidate selection and structural evaluation

For IL-7R*α*, AF3 verification included all designs with AF2 interface PAE < 8 Å, supplemented by all designs with interface PAE < 10 Å from IgGM, AntiBMPNN, and PPIFlow *×* ProteinMPNN, yielding 1,551 unique prediction tasks after deduplication (run with random seed 1, precomputed antigen MSAs, and full AF3 MSA/template pipelines for VHHs).

#### Selection of IL-7R*α* candidates for experimental testing

Experimental candidates for IL-7R*α* were selected according to pre-specified selection rules. All 21 IgGM designs passing interface PAE < 10 Å were retained. For PPIFlow and RFantibody paired with AntiBMPNN, candidates were required to have initial Rosetta ΔΔ *G* < *−*30 REU; all other non-IgGM combinations required both ΔΔ *G* < *−*30 REU and antigen-aligned VHH C*α* RMSD < 10 Å. Non-IgGM combinations were ranked by descending top-ranked AF3 ipTM (breaking ties sequentially by lower AF2 interface PAE, lower ΔΔ *G*, and design ID), taking the top 20 candidates from each of the 9 non-IgGM combinations (180 designs) plus 21 IgGM designs to yield 201 candidates.

#### BoltzGen native pipeline on IL-7R*α*

BoltzGen’s native sequence design and filtering workflow^12^ was analyzed in parallel. Four native inverse-folding sequences were generated per backbone (80,000 total candidates) using default VHH design settings, refolded with 3 recycles, 200 sampling steps, and 5 diffusion samples. Filters required complex and VHH refolded backbone RMSD *≤* 2.5 Å, excluded unknown residues and newly introduced cysteines at designable positions, and capped individual amino acid compositions for Ala, Gly, Glu, Leu, and Val at *≤* 30%. After pooling across all four frameworks, candidates were ranked via weighted ranks of interface ipTM, VHH pTM, minimum inter-chain PAE, interface hydrogen bonds, salt bridges, and buried surface area. The top 20 global designs were combined with the 201 combinatorial designs to form the 221 experimentally tested candidates.

#### Multi-paradigm *de novo* VHH design targeting PD-L1

Four pipelines—OpenDDE-Harness, HalluDesign, BoltzGen, and Germinal—were deployed against PD-L1 to evaluate LLM-guided sequence iteration, structure–sequence co-optimization, diffusion generation, and gradient-based optimization, respectively. Each workflow integrated complex structure prediction, interface evaluation, and sequence liability filtering, resulting in 105 newly designed candidates submitted for wet-lab testing: 40 from BoltzGen, 25 from OpenDDE, 20 from Germinal, and 20 from HalluDesign.

#### OpenDDE-Harness iterative design

Starting from a parental VHH with fixed framework regions and fixed CDR1, CDR2, and CDR3 lengths (10, 10, and 17 amino acids, respectively), an LLM proposed 16 candidate sequences per round. VHH–PD-L1 complex structures were predicted with OpenDDE, and a population capped at 20 candidates was updated based on ipTM, pLDDT, model loss, and hotspot contacts to seed subsequent rounds. Every five rounds, an LLM reflection step was performed and SolubleMPNN replaced one LLM mutation round. Following iterative optimization, passing backbones underwent further sequence diversification using SolubleMPNN (sampling 40 sequences per backbone and retaining the top 4 by MPNN score for re-prediction), restricting mutations to CDR residues located > 3 Å from the antigen. From 176 non-redundant passing designs, filtering by ipTM *≥* 0.90 and ipSAE *≥* 0.75^36^ retained 42 sequences, which were further narrowed to 28 based on hotspot contacts, CDR interface contribution, atomic clashes, and mammalian expression sequence liabilities. Finally, 25 candidates were prioritized with C*α* RMSD *≤* 1.5 Å relative to the reference VHH and < 80% concatenated CDR sequence identity across selected designs.

#### HalluDesign structure–sequence co-design

Using KN035 as the VHH scaffold ^37^ with fixed framework regions and variable CDR1, CDR2, and CDR3 lengths set to 6–10, 6–10, and 19–23 amino acids, respectively, initial binding poses were docked around specified PD-L1 hotspot residues and refined via alternating structure–sequence optimization. Each trajectory ran for 20 iterations; in each round, AntiBMPNN generated 8 sequences^30^, of which 1 was retained after side-chain packing and CoDP scoring, followed by complex structure updates via AlphaFold3 partial diffusion. At trajectory completion, the top 2 candidates by AF3 ipTM underwent template-free complex structure re-prediction using Protenix v2. Across 1,000 completed trajectories (2,000 records), the top 50 candidates ranked by the lower of AF3 and Protenix v2 ipTM scores were selected. An equally weighted composite score integrating minimum ipTM, Protenix ipSAE, inter-predictor complex pose RMSD, aggregation propensity, buried unsatisfied hydrogen bonds, and ΔΔ *G* was then used to select 20 deduplicated experimental candidates.

#### BoltzGen diffusion-based design

Targeting the designated PD-L1 binding surface with fixed VHH frameworks and variable CDR lengths across all three CDRs, candidates were generated through diffusion backbone sampling, inverse-folding sequence design, Boltz-2 complex structure re-prediction ^12,38^, and structural/interface profiling. From 200,000 generated sequences, 40 candidates were selected for experimental testing using BoltzGen’s native ranking protocol.

#### Germinal gradient-based optimization

Initialized from frameworks 3EAK, 5JDS, and V7R-2E9^39–41^ with fixed native CDR lengths, multi-stage gradient-based sequence optimization was performed under joint constraints of human IgLM sequence priors, structural confidence, interface contacts, and secondary structure restraints^11,42^. Backbones passing initial filtering underwent AbMPNN sequence redesign ^11,43^ (40 sequences sampled per backbone, up to 4 retained), followed by independent complex structure prediction with Protenix and interface evaluation via PyRosetta^4,44^ across pLDDT, ipTM, PAE, structural self-consistency, hotspot contacts, CDR interface contribution, shape complementarity, interface hydrogen bonds, and hydrophobicity. Across 2,703 initiated trajectories, 500 completed initial hallucination and 270 passed primary filtering, yielding 1,080 AbMPNN-redesigned sequences, of which 233 satisfied structural and interface filters. Candidates were ranked using Germinal’s final 9-metric weighted percentile scheme (weight 0.15 for interface hydrogen bonds and 0.10 each for IgLM log-likelihood, shape complementarity, pDockQ2, CDR3 hotspot contacts, binder score, CDR SAP, AbMPNN score, and deviation from the optimal 50%–60% interface hydrophobicity window, normalized by total weight 0.95), selecting the top 20 candidates for experimental testing.

#### Computational resource and cost analysis

GPU-hours were calculated as wall-clock runtime multiplied by the number of GPUs utilized, and CPU core-hours were recorded from actual allocated cores on AMD EPYC 7452 32-Core Processors. Backbone generation with BoltzGen and PPIFlow was executed on NVIDIA RTX PRO 5000 (72 GB) GPUs, whereas MPNN tasks, RFantibody, and IgGM ran on NVIDIA RTX 4090 GPUs. Peak VRAM usage was extracted from system monitoring logs. Computational costs were estimated using unit rates of ¥2.34 per GPU-hour for RTX 4090, ¥5.50 per GPU-hour for RTX PRO 5000, and ¥0.035 per allocated CPU core-hour.

#### Experimental validation

The wet-lab experiments were conducted primarily by Sino Biological (Taizhou, China).

#### VHH expression, purification and sample quality

His-tagged VHHs were expressed by transient transfection of suspension CHO-K1 cells. Culture supernatants were harvested five days after transfection. VHHs were purified by nickel affinity chromatography with imidazole elution, and the eluates were buffer-exchanged into phosphate-buffered saline (PBS, pH 7.4). Protein concentrations were determined by UV absorbance, and the purified preparations were assessed by SDS-PAGE and size-exclusion chromatography (SEC).

#### Binding measurements by biolayer interferometry

VHH–antigen binding was assessed by biolayer interferometry (BLI) using an Octet RH16 instrument (Sartorius) at 30 *^◦^*C. In the primary assay configuration, His-tagged VHHs were captured on HIS1K biosensors for 300 s, and antigens were used as soluble analytes. In assays using Protein A biosensors, antigens were captured on the biosensors and VHHs were used as soluble analytes. The PBS-based running buffer contained bovine serum albumin and Tween 20. The association and dissociation phases lasted 120 s and 180 s, respectively.

For single-concentration screening, analytes were tested at 2 *µ*M. For kinetic measurements, selected VHH–antigen pairs were tested at six analyte concentrations prepared by serial threefold dilution. The highest concentration was typically 2 *µ*M. Reference-corrected sensorgrams were fitted to a 1:1 binding model using Octet analysis software to estimate the association rate constant (*k*_on_), dissociation rate constant (*k*_off_), and equilibrium dissociation constant (*K_D_*).

#### Thermal stability and aggregation measurements

Thermal unfolding and aggregation of VHHs were assessed using a Panta instrument (NanoTemper Technologies). Measurements were performed in PBS at a target protein concentration of 1 mg/mL. Samples were clarified by centrifugation and loaded into quartz capillaries. During heating, intrinsic fluorescence was monitored by nano differential scanning fluorimetry (nanoDSF), and changes in particle size were monitored by dynamic light scattering (DLS).

Data were analyzed using Panta Analysis software. The unfolding onset temperature (*T*_onset_) and melting temperature (*T_m_*) were determined from the onset and inflection point of the unfolding transition in the intrinsic fluorescence ratio trace, respectively. The aggregation onset temperature (*T*_agg_) was determined from the onset of an increase in the DLS-derived cumulant radius.

#### Nonspecific binding by BVP ELISA

Microplate wells were coated with baculovirus particles (BVPs) overnight at 4 *^◦^*C and blocked for 1 h at room temperature. Diluted VHH samples were incubated in the coated wells for 1 h at room temperature. Sample dilution buffer served as the blank, and positive and negative controls were included. After washing, bound VHHs were detected by incubation with a horseradish peroxidase (HRP)-conjugated secondary antibody for 1 h at room temperature. Following a further wash, color was developed for 10 min at room temperature in the dark. The reaction was stopped, and absorbance was measured at 450 nm.

## Data availability

The data supporting the findings of this study are available on the Spiritein website at https://www.spiritein.com/.

## Code availability

The computational workflows and configuration files for the IL-7R*α* design benchmark are available at https://github.com/SpiriteinTech/AbGround.

## Footnotes

1 An earlier public report summarized a subset using a different binding endpoint. The results here use the current cohort and the fitted-affinity endpoint defined below.

## Supplementary Figures

**Supplementary Fig. 1.**
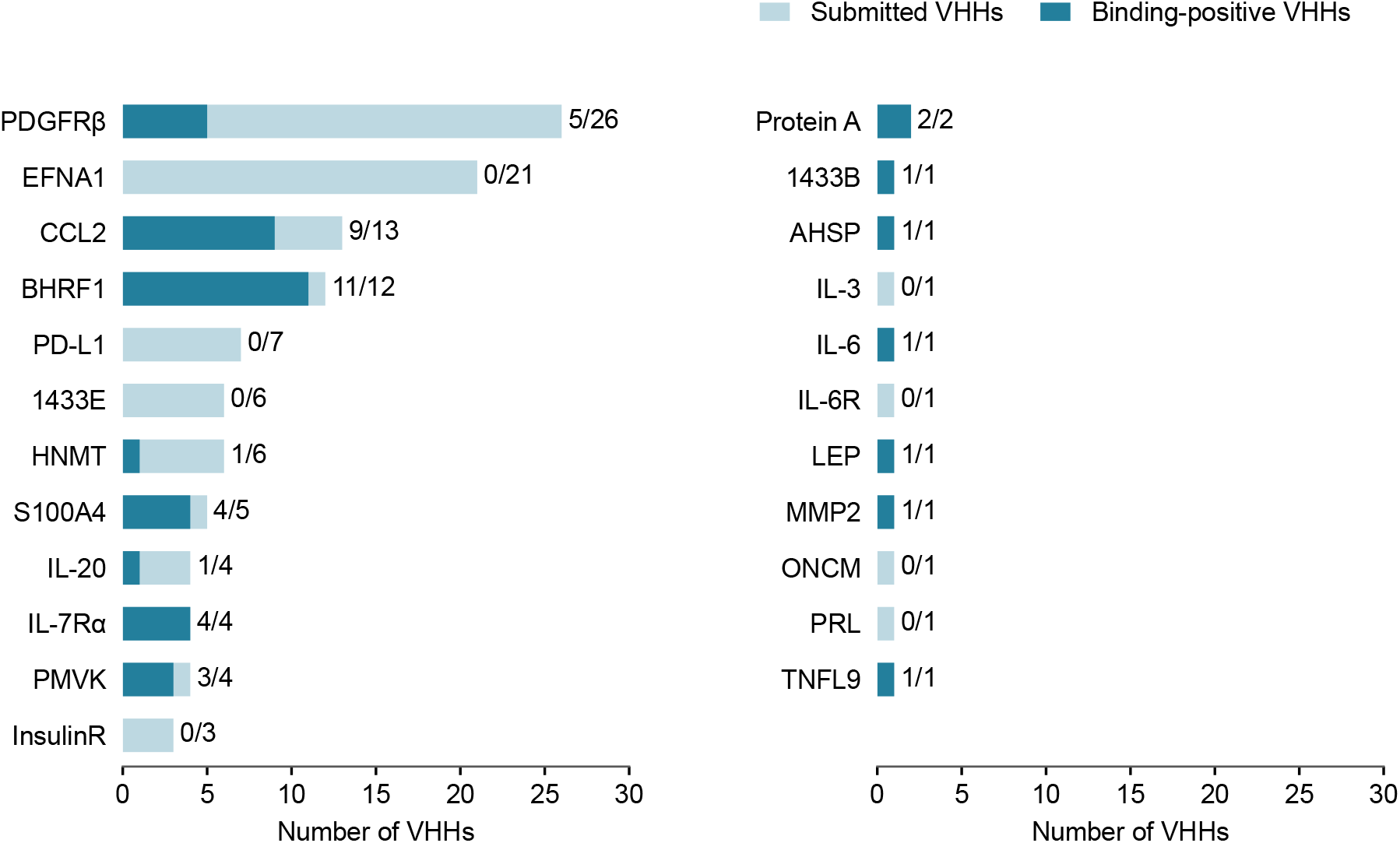
Submitted and binding-positive VHHs by target in the independent retesting cohort.

**Supplementary Fig. 2.**
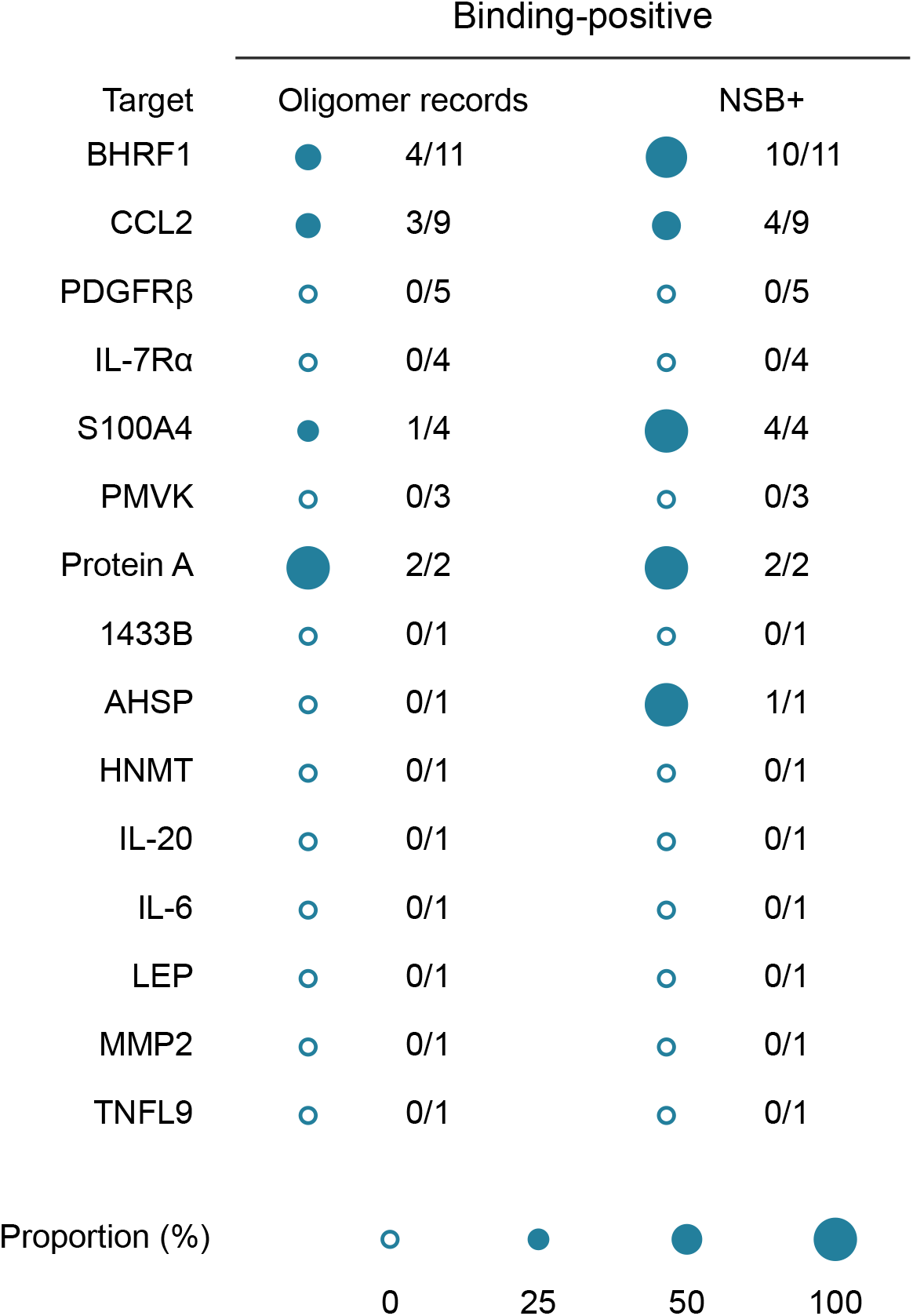
Oligomer records and nonspecific binding signals among binding-positive VHHs, grouped by target. Fractions give the count and denominator for each endpoint.

**Supplementary Fig. 3.**
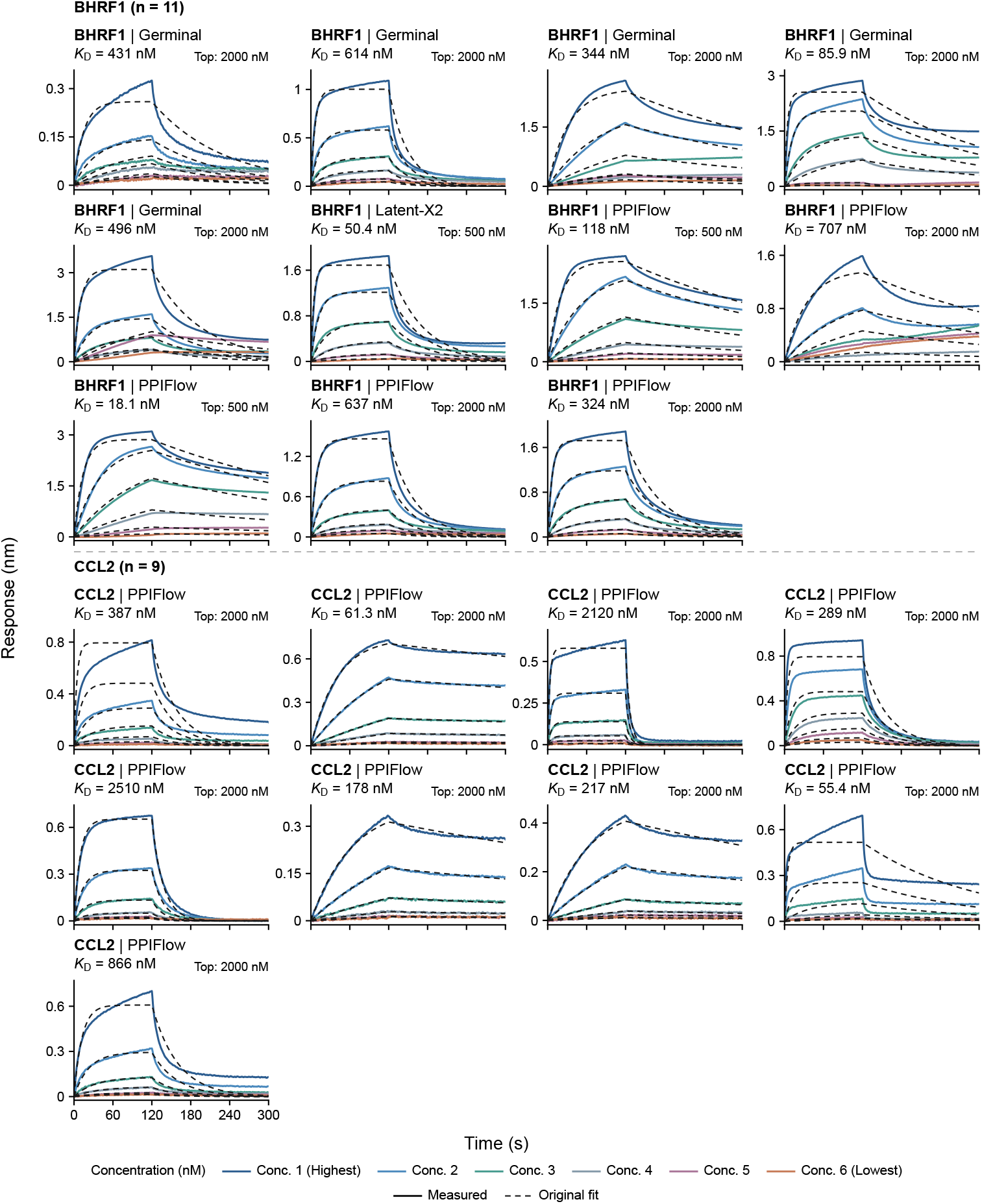
BLI sensorgrams and fitted curves for independently retested VHHs against BHRF1 (11 VHHs) and CCL2 (9 VHHs). Solid lines show measured responses, and dashed lines show fitted curves.

**Supplementary Fig. 4.**
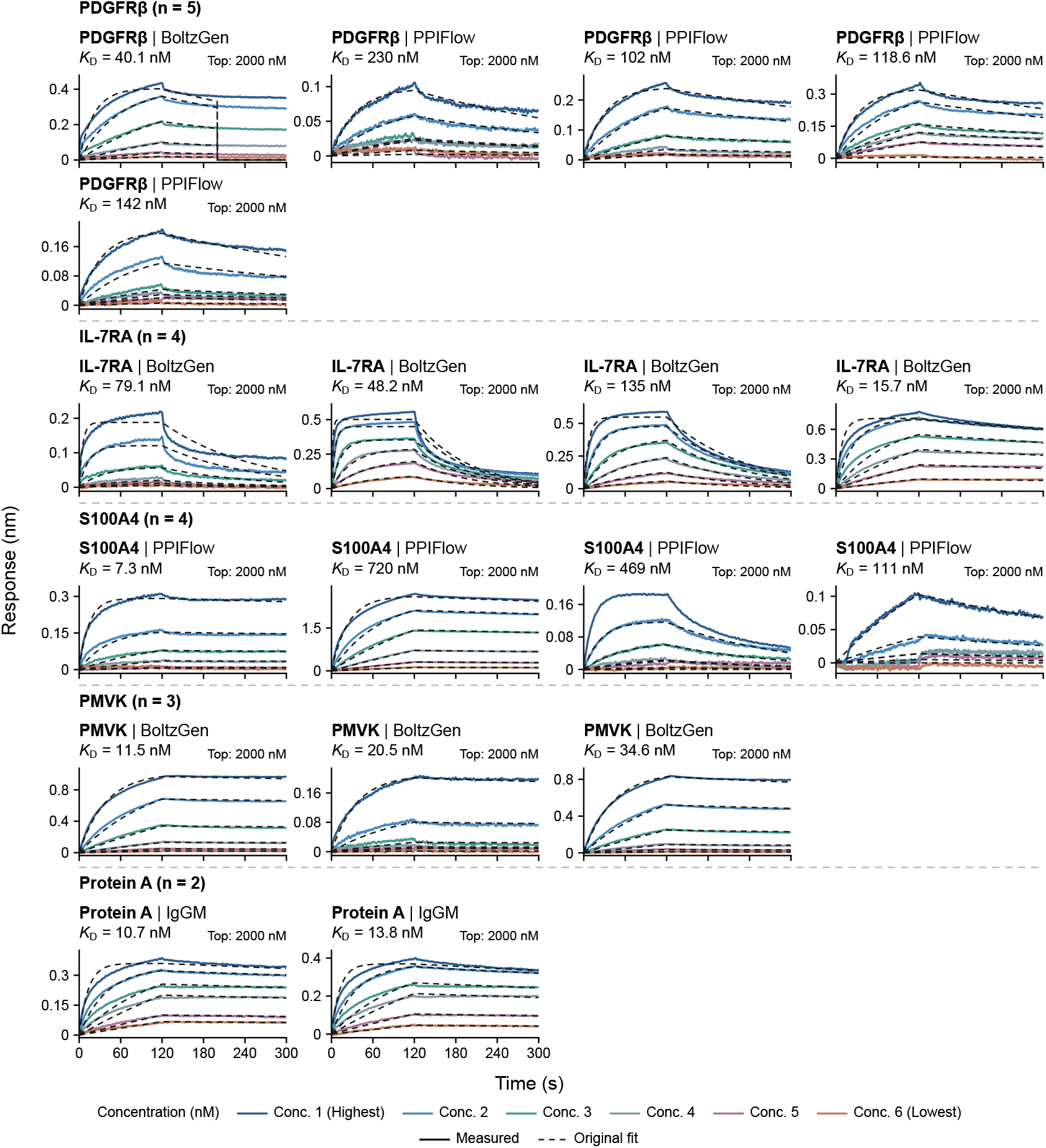
BLI sensorgrams and fitted curves for 18 independently retested VHHs against PDGFRβ, IL-7Rα, S100A4, PMVK and Protein A. Solid lines show measured responses, and dashed lines show fitted curves.

**Supplementary Fig. 5.**
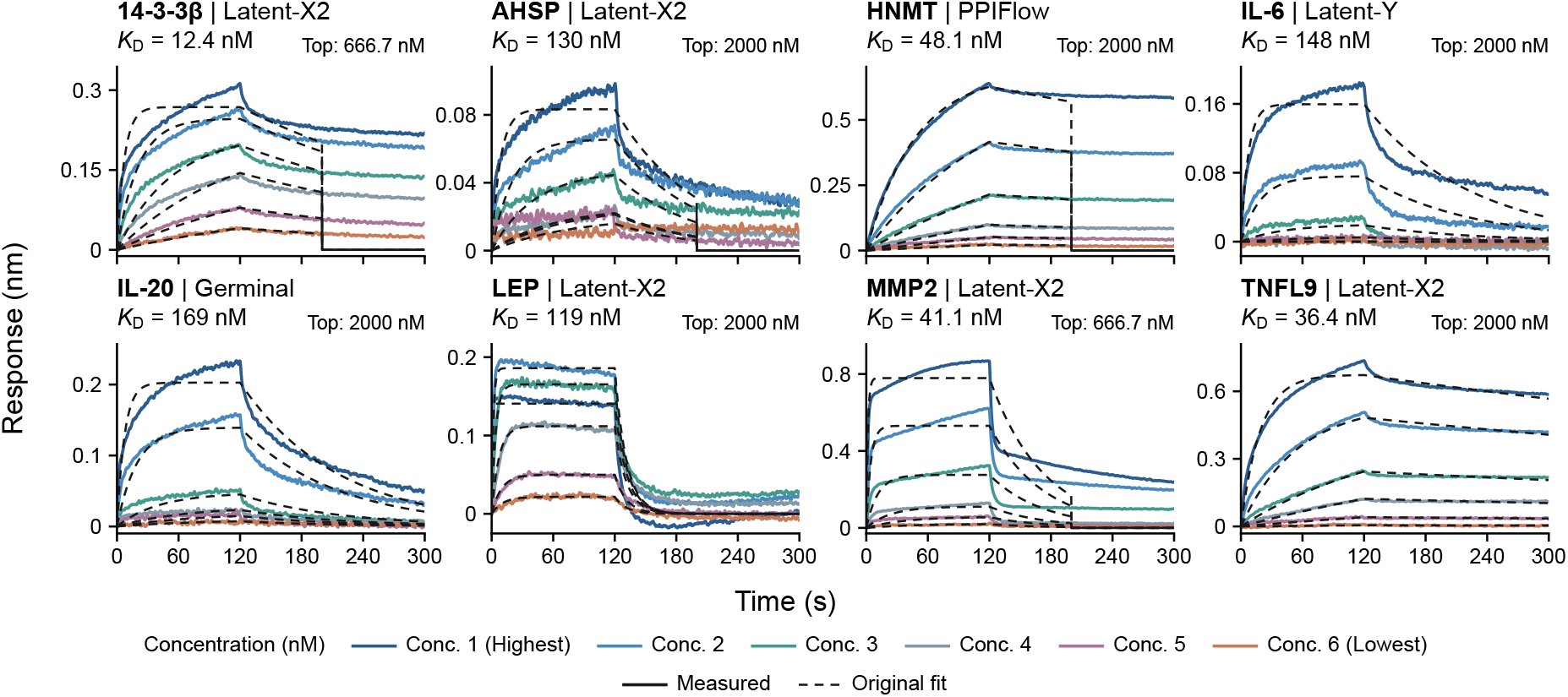
BLI sensorgrams and fitted curves for eight independently retested VHHs, one per target. Solid lines show measured responses, and dashed lines show fitted curves.

**Supplementary Fig. 6.**
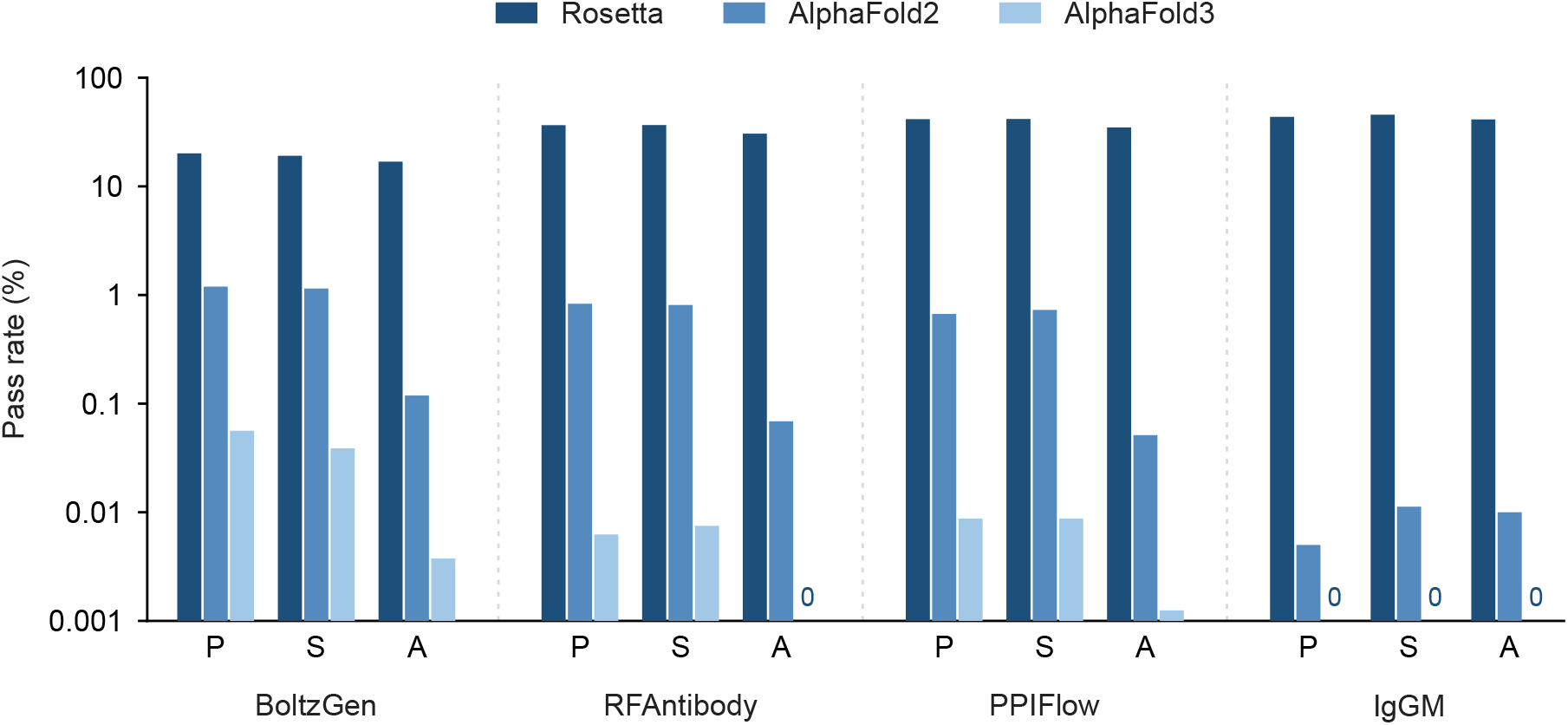
Computational screening pass rates in the IL-7Rα campaign.

**Supplementary Fig. 7.**
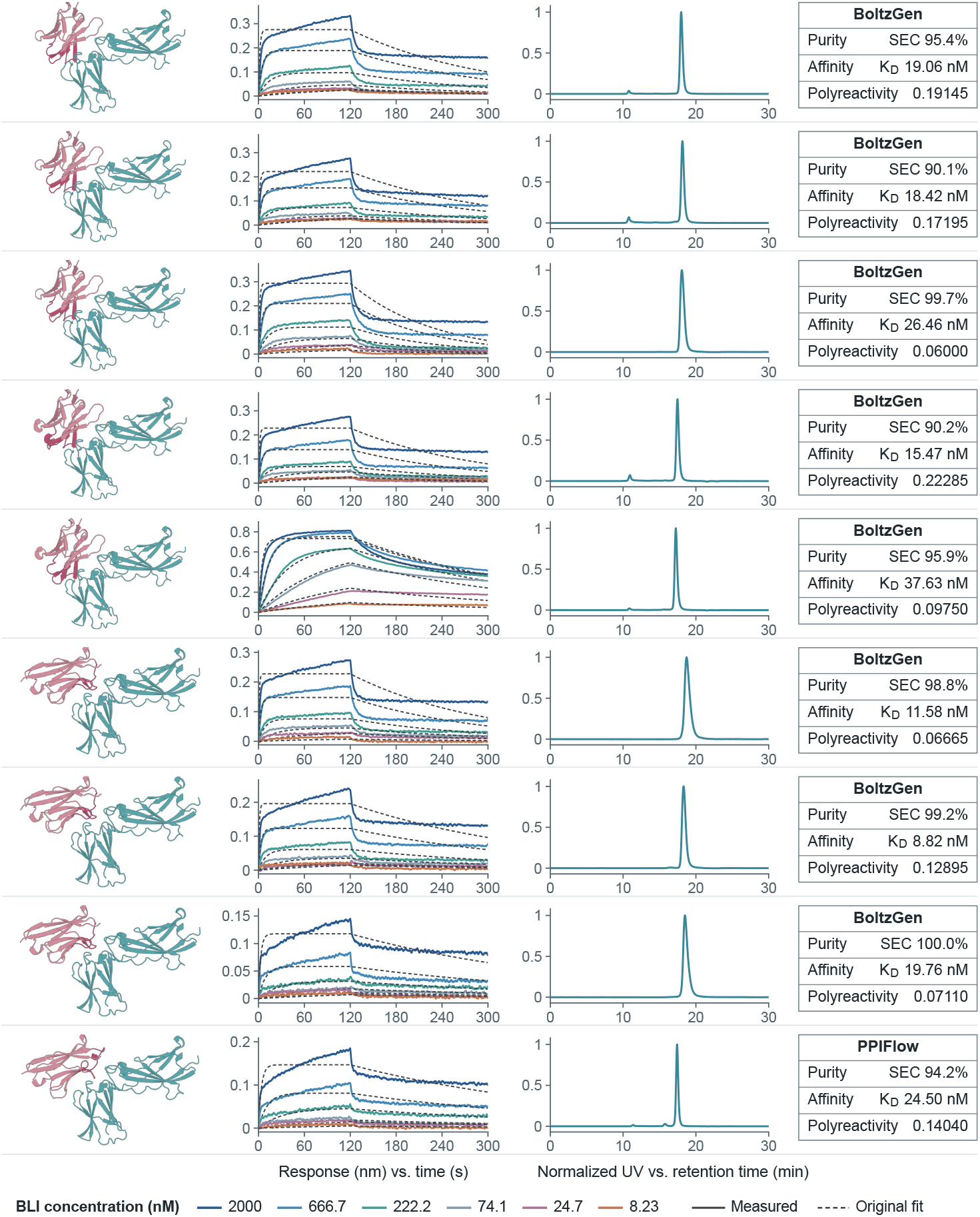
Structures and characterization of the nine prospective IL-7Rα hits. Each row shows one VHH complex, its biolayer interferometry (BLI) sensorgrams and size-exclusion chromatography (SEC) profile. The accompanying table lists the design method, SEC purity, affinity and polyreactivity measurement.

**Supplementary Fig. 8.**
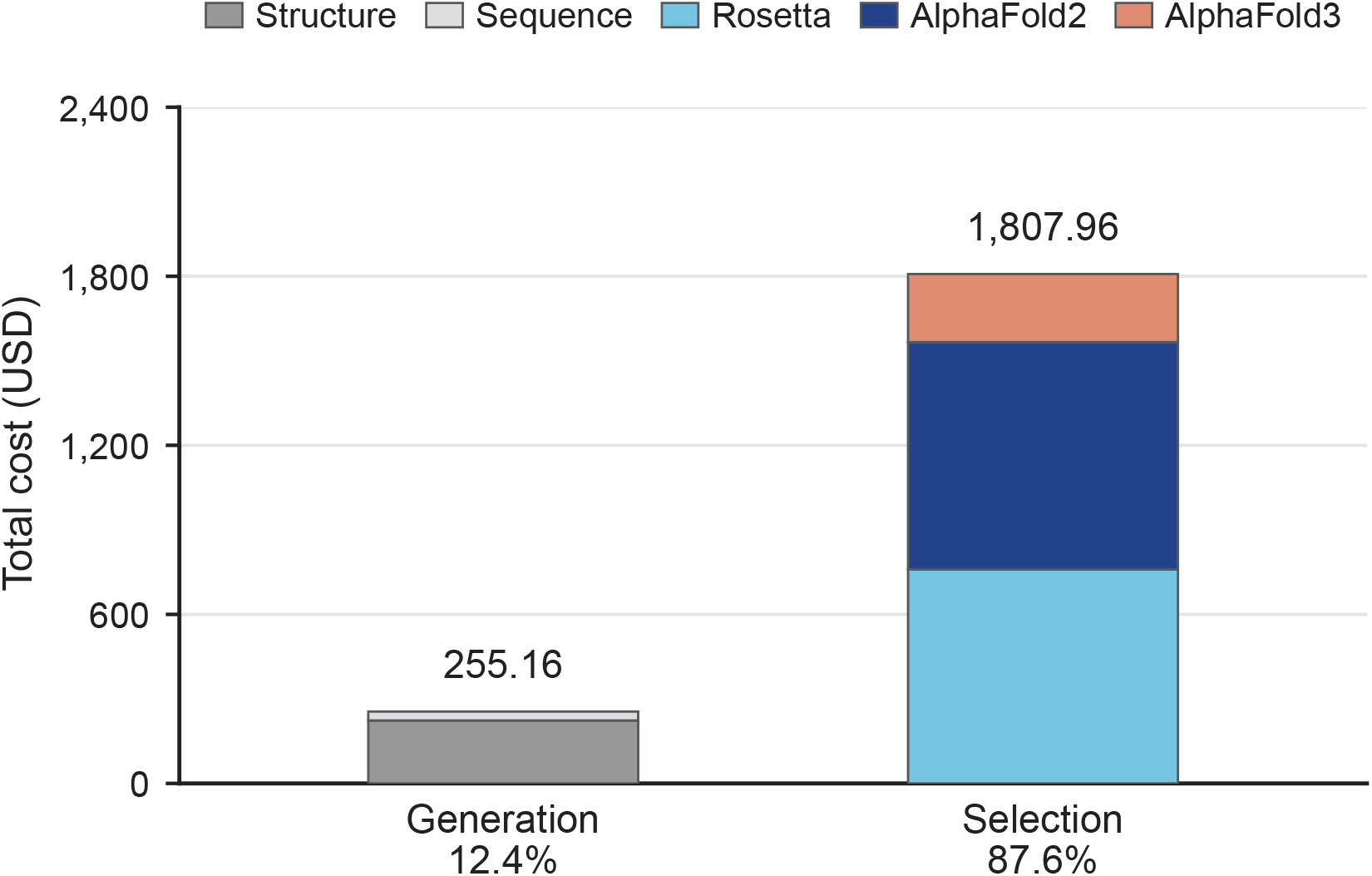
Generation and screening costs in the IL-7Rα campaign.

**Supplementary Fig. 9.**
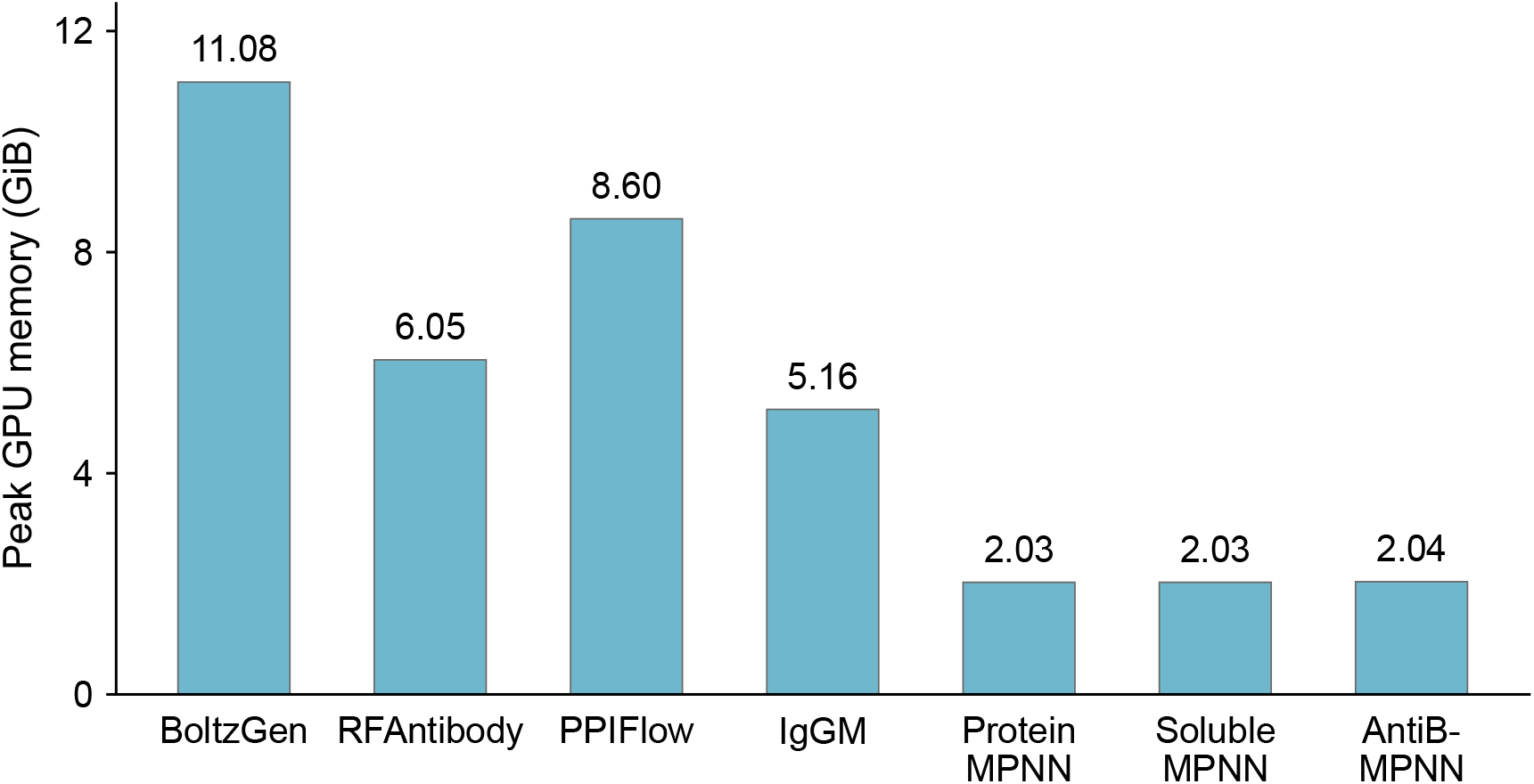
Each bar shows the highest sampled device memory usage for the corresponding model across the available IL-7Rα run logs, in GiB.

**Supplementary Fig. 10.**
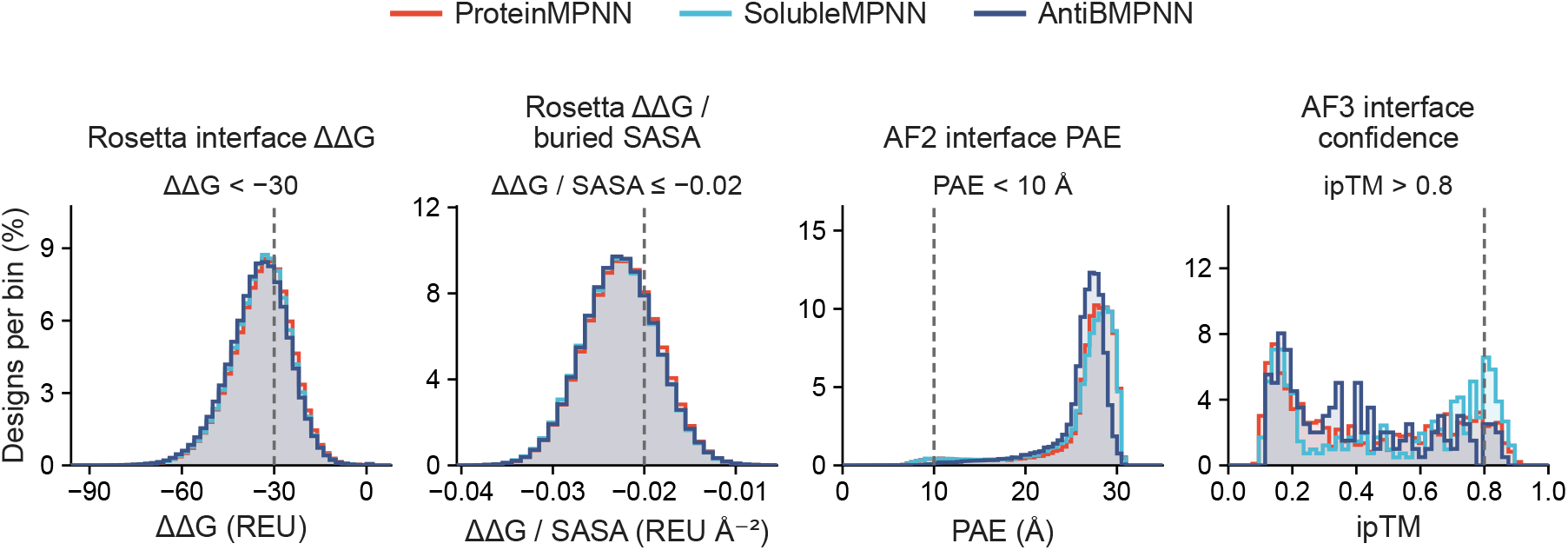
Distributions of interface scores across three sequence-design models. The panels show results for IL-7R*α*. From left to right, the four columns show Rosetta interface ΔΔG, ΔΔG normalized by buried SASA, AF2 interface PAE, and AF3 ipTM. Each curve pools designs from the four backbone generators and four VHH templates for a given target and sequence-design model. Each group is normalized by all valid scores at the corresponding stage. Dashed lines indicate the reference thresholds for individual metrics.

**Supplementary Fig. 11.**
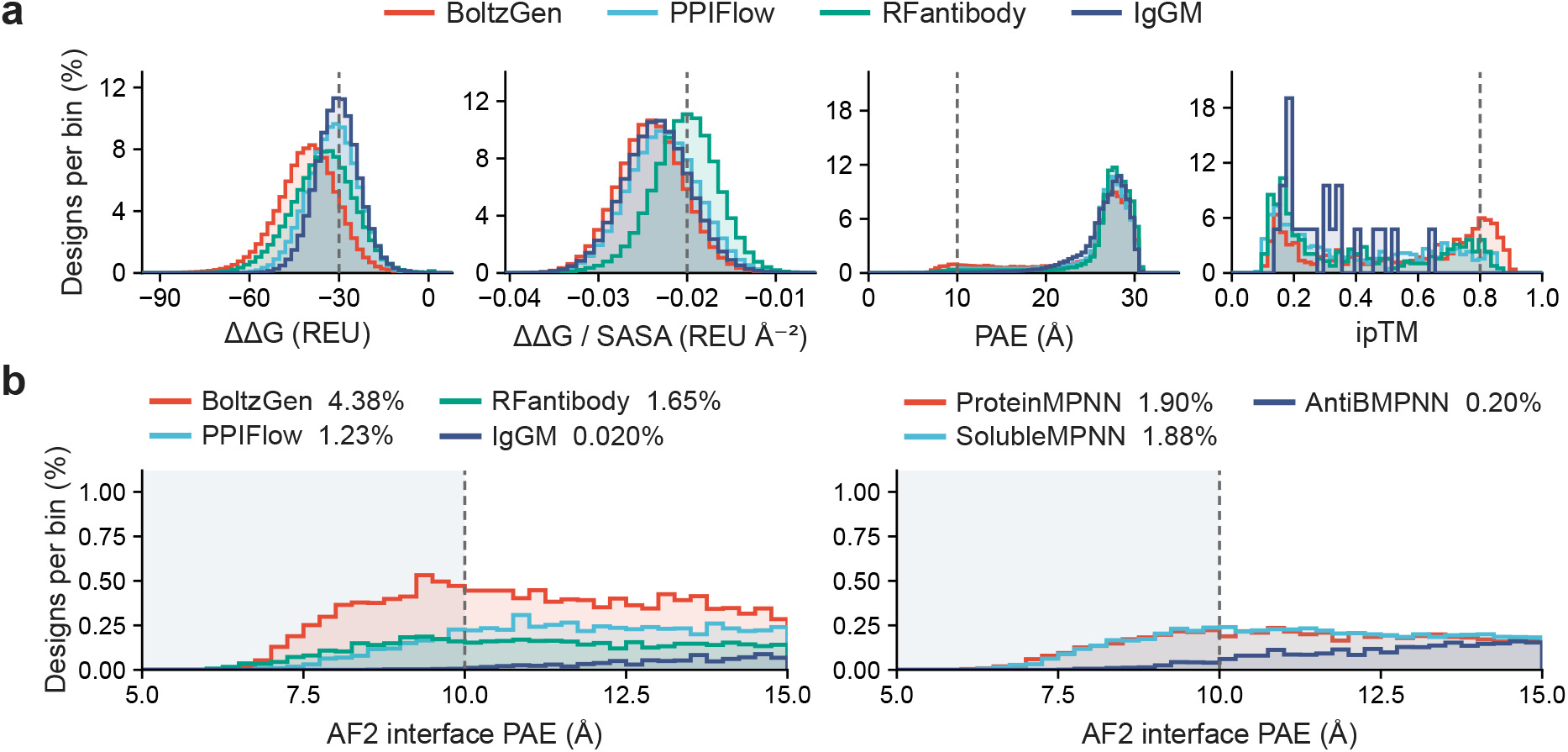
Interface score distributions by backbone generator and AF2 interface PAE by design method. Panels a and b show results for IL-7R*α*. The upper panels show interface-score distributions by backbone generator. The lower panels show AF2 interface PAE grouped by backbone generator and by sequence-design model. Vertical dashed lines mark reference thresholds.

